# Current practices and barriers in metadata reporting for video tracking assays

**DOI:** 10.64898/2026.12.14.773220

**Authors:** Steffi Bredemeyer, Madhu Nagathihalli Kantharaju, Ivan Ezquerra-Romano, Nils Klüver, Stefan Scholz, Deborah Schmidt, Riccardo Massei

**Affiliations:** Helmholtz Centre for Environmental Research - UFZ, Research Data Management - RDM, Leipzig, Germany; Helmholtz Centre for Environmental Research - UFZ, Department of Monitoring and Exploration Technologies, Leipzig, Germany; Helmholtz Centre for Environmental Research - UFZ, Department of Ecotoxicology, Leipzig, Germany; Max Delbrück Center for Molecular Medicine in the Helmholtz Association (MDC), Berlin, Germany; Humboldt Universität zu Berlin, Faculty of Life Sciences, Berlin, Germany; HELMHOLTZ IMAGING, Max Delbrück Center for Molecular Medicine in the Helmholtz Association (MDC), Berlin, Germany

## Abstract

Video tracking assays (VTAs) are widely used to quantify movement and behavior across ecotoxicology, neuroscience, and behavioral biology. Yet the metadata needed to interpret and reuse their results are often incompletely reported. We assessed current practices through a community survey, capturing which metadata researchers consider essential, and a structured review of 92 published studies describing how metadata are reported in practice. Respondents rated tracking software, frame rate and video resolution as highly important, yet the literature revealed widespread gaps. Detailed hardware and acquisition parameters such frame rate and resolution were reported in fewer than half of the studies, and no study reported the complete set of parameters assessed. Metadata were documented almost exclusively as unstructured free text, without machine-readable formats, controlled vocabularies, or persistent identifiers, and raw data and code were rarely shared. Incomplete, non-standardized reporting is thus a field-wide barrier to reproducibility and reuse. We argue for a community-endorsed, tiered minimum-reporting standard for VTAs that supports FAIR, machine-actionable metadata.

## 1. INTRODUCTION

Video Tracking Assays (VTA) are quantitative methods for measuring changes in movements and basal activities in unicellular or multicellular organisms^1,2^. Their applications span a wide range of biological questions and model systems, from terrestrial to aquatic organisms. In terrestrial invertebrates such as insects, VTAs are used to study behaviors like mating and territorial movement, yielding insights into ecological interactions and species survival strategies ^3^. Zebrafish, as larvae and adults, have become a central model across both ecotoxicological and neuroscience research, used to assess chemical exposure as well as to screen neuroactive compounds and phenotype disease models^4–6^. In rodents, VTAs underpin behavioral phenotyping of disease models and the characterisation of drug responses^7–9^. Across these systems, VTAs are particularly valuable where they detect effects at lower exposure concentrations than traditional tests, increase diagnostic capacity, and link individual behavioral changes to population-level effects^10–12^. Video recordings are typically acquired using cameras or microscopes and then post-processed using commercial or in-house tools. These tracking tools form an integral part of the analysis workflow: they convert raw video into quantitative movement data, from which specific behaviors can be derived. The final goal is to quantify specific behaviors as a response to experimental treatment such as exposure to drugs or chemicals as a potential indicator of adverse effects^13,14^.

VTAs generate large amounts of heterogeneous data, including video files, tracking and activity results, methodological protocols, and video recording metadata stored in various file formats. While computational methods and data volumes grow in complexity, researchers must be able to reproduce, validate, and compare VTA results across datasets and laboratories. Reanalyzing existing VTA datasets can yield new biological insights without requiring additional experiments. To support the validation and reuse, VTA data and associated reports should follow the FAIR principles of findability, accessibility, interoperability, and reusability^15^. In particular, metadata regarding experimental design, instrument hardware, or tracking algorithms need to be reported consistently and in machine-actionable formats, enabling automated and AI-based analysis. Nevertheless, an integrative overview of existing VTAs metadata standards is still lacking.

In this work, we assess reporting practices in experiments using VTAs. We focused on two domains that rely heavily on VTA acquisition and analysis, and that face similar challenges in metadata completeness and data sharing: ecotoxicology and biomedical science. In ecotoxicology, VTAs quantify locomotor and swimming behavior in aquatic organisms and activity patterns in terrestrial invertebrates exposed to chemical contaminants. These behavioral endpoints often respond at lower exposure concentrations than classical apical measures such as mortality or reproduction^16,17^. In biomedical science, researchers use VTAs to characterize behavioral phenotypes in animal models relevant for human health, primarily rodents and zebrafish larvae, in neurological, pharmacological, and neurotoxicological contexts^13,18,19^. We used two complementary approaches to examine current reporting practices in VTA experiments across both domains. First, we conducted a community survey to identify the metadata they consider essential for data reuse and reproducibility, to explore current data sharing practices and perceived barriers, and to assess the community’s adoption of standardized reporting guidelines. Second, we reviewed metadata reporting through manual screening of 92 published studies in ecotoxicology and biomedical science. With this combined approach, we identify gaps in metadata coverage that limit FAIRness in studies using video tracking assays.

## 2. COMMUNITY SURVEY

We conducted a community survey to assess current practices, needs, and challenges related to metadata collection, reporting, and sharing in VTA experiments. The survey aimed:

- to identify metadata that researchers consider essential for reproducibility and data reuse,
- to understand current data management and sharing practices,
- to evaluate the adoption of existing metadata standards and reporting guidelines within the community.

A complete overview of the survey and single questions for each section is provided in the survey results file (survey_results.xlsx) in the Zenodo repository (see Data Availability).

### 2.1 Survey Design and Data Collection

The survey was hosted on LimeSurvey CE from 25 March to 12 August 2026. We distributed the survey to researchers in ecotoxicology, neuroscience, and behavioral biology via professional networks and community mailing lists. The survey was structured into five main thematic sections. In the first section, we asked about the respondent’s career and research field. In the second section, we asked how scientists perceive the importance of metadata items across seven categories. The third section focused on data management and transparency practices. The fourth section captured awareness and adoption of existing metadata reporting standards. The fifth section had an open-ended box for respondents to add additional comments.

### 2.2 Survey ethics and consent

This study involved a voluntary, anonymous online survey. All participants provided informed consent before participating. The ethics advisory board of the authors’ institution confirmed that no formal ethics approval was required for this type of anonymous survey, given the voluntary participation, informed consent, anonymous data collection, and absence of identifiable risks to participants. All data were collected and stored according to the data privacy rules of MDC Berlin (https://www.mdc-berlin.de/content/limesurvey). Participants’ responses were anonymised and used only for research purposes; aggregated, anonymous results are shared openly (see Data Availability). At the end of the survey, participants could optionally provide an email address to receive a summary of results. Email addresses, if provided, were stored separately from survey responses and used only for this follow-up; access was restricted to selected MDC personnel. Email addresses will be stored until the end of the project (September 2027) and then deleted.

## 3. LITERATURE REVIEW

### 3.1 Literature research strategy

We manually conducted a structured literature review of studies using VTAs to compare reported practice with the community’s perception and expectations. The objective was to identify which experimental, analytical, and computational metadata are consistently reported and which information is frequently omitted or unreported. We conducted literature searches on 12/11/2025 (PubMed) and 06/01/2026 (PMC), including studies that used a VTA to automatically quantify behavioral or movement changes from video frames. We searched PubMed for ecotoxicology and PMC for biomedical science, focusing the PMC search on neuroscience given the high volume of VTA applications in that area. Although VTA applications cut across these fields, this database-based split reflects our search strategy rather than a strict separation of methods or model organisms.

### 3.2 Search strings

Searches were performed programmatically using the API in Python to query PubMed for ecotoxicological studies and PMC for the biomedical strand, using “neuroscience” as the primary search term given the high volume of VTA applications in that area^20^. We adapted the PubMed search string from the EthoCRED framework^16^ and adjusted it to optimize sensitivity and specificity for VTA-based studies. EthoCRED was developed to guide the reporting and evaluation of the relevance and reliability of behavioral ecotoxicity studies, and its search string covers a broad range of behavioral endpoints, test organisms, and chemical exposures. To focus on studies that used automated video tracking, we added technical terms for video tracking and video tracking software. PMC records were ranked by relevance using the API setting “sort=relevance”, and the most recent eligible articles within this prioritized set were selected for manual screening. The complete search strings are provided in Supplementary Note 1, and the code used to run the searches is available on GitHub (see Code Availability).

### 3.3 Study Selection

Studies were eligible if they used automated video-based tracking to quantify behavioral or movement changes from video frames and presented original data. We excluded reviews, meta-analyses, and purely theoretical or computational work, as well as studies using only manual movement scoring. Database records were further restricted to predefined publication windows: 2017–2025 for ecotoxicology and 2023–2025 for biomedical science. The wider window for ecotoxicology reflects its smaller and more dispersed literature, whereas the larger and more recent body of biomedical video-tracking work allowed a narrower, three-year window. Papers suggested by experts were not subject to this publication-window restriction but met all other eligibility criteria.

### 3.4 Data extraction, categorization and selection criteria

Text screening and metadata extraction were performed by a single reviewer and were not independently duplicated. The reviewer collected metadata directly related to the VTA experiments. Other experiments described in the same publication were excluded (e.g., if a study used a microscope for a purpose other than video tracking, its details were not recorded).

Metadata categories were identified inductively through iterative reading of a subset of included papers and consolidated into a stable extraction schema before systematic data collection. All studies were then assessed against this fixed schema, which defined every parameter extracted. The complete list of parameters is given as the column headers of the extraction table (extraction_table.xlsx) and defined in the accompanying README (README.md), both available in the Zenodo repository (see Data Availability). Parameters were organized into five categories: data management and availability, video hardware, acquisition parameters, tracking and analysis parameters, and experimental conditions (Table 1).

**Table 1:** List of the main metadata categories identified during literature review and consolidated into the extraction schema prior to systematic data collection

| **Category** | **Description** | **Number of parameters** |
|---|---|---|
| **Data management and availability** | Information about data handling and accessibility | 10 |
| **Video hardware** | Information regarding the camera or microscopy hardware | 9 |
| **Acquisition parameters** | Information about video and microscopy acquisition settings such as resolution, frame rate, illumination, and exposure | 14 |
| **Tracking and analysis parameters** | Information regarding the tracking software and potential downstream analyses/statistics | 5 |
| **Assay experimental conditions** | Information about the experimental arena, species, and conditions | 7 |

Parameters expected in every study (e.g., frame rate, gain, resolution) but not stated were coded as “not reported”, representing a documentation gap. Other parameters apply only to certain study designs; for example, microscope specifications only to microscopy-based setups. For these conditionally applicable parameters, it was often impossible to tell whether absence meant “not reported” or “not applicable”; all such cases were conservatively coded as “not reported”, and reported frequencies should be interpreted accordingly.

Some studies used integrated commercial systems that combine a fixed arena, camera, and proprietary software in a single closed unit (e.g., ZebraBox, DanioVision; n = 20). For these systems, hardware and software parameters fixed by system design were coded as “reported” when the system identity and version was stated, since system-level specifications are publicly accessible via manufacturer documentation. Parameters that cannot be inferred from system identity alone were coded as “not reported”.

## 4. DATA ANALYSIS

All data were analyzed using R (version 4.3.3) with ggplot2 (version 4.0.1) and PRISMA2020 (version 1.1.1). For study selection and manual screening, Python (version 3.12.11) and Zotero (version 9.0.1) were used. Detailed coding rules and per-field operational definitions, including the treatment of raw data and video files, code for literature search and figure creation can be found at the GitHub Repository (see Code Availability).

## 5. RESULTS

To identify gaps in metadata coverage that limit the FAIRness of studies using video tracking assays, we combined community perspectives from a survey with an analysis of reporting practices in the published literature.

### 5.1 Study Selection

#### Survey

The survey export contained 75 records in total, including incomplete entries. This figure includes people who opened the survey but answered no questions at all (n=5), people who only agreed (n=15) or disagreed (n=1) to the privacy notice without answering any further questions, and those who started but did not complete the survey (n=27). Completion was defined as reaching the final survey page; by this criterion, 27 respondents completed the whole survey (see the disposition overview in survey_results.xlsx in the Zenodo repository; see Data Availability).

Response counts vary by item and are reported as counts (n) and percentages. For questions that allowed multiple selections, we report the percentage relative to the number of respondents who answered that item, which may sum to more than 100% as each respondent could select several options. The full results for all questions are provided in survey_results.xlsx (see Data Availability), which additionally reports, for multiple-answer questions, the percentage relative to all responses. Results are presented below following the structure of the survey, first summarizing current practice reported from the community, then reporting rates found in the literature review.

#### Literature

For the manual literature review, the final set included 42 ecotoxicology papers and 50 biomedical science papers (Fig. 3A). We searched PubMed for ecotoxicology (82 records) and PMC for biomedical science (827 records), 909 in total. The 779 lowest-ranked PMC records were removed for feasibility reasons, leaving the 48 highest-ranked by relevance (sort=relevance), while all 82 ecotoxicology records were retained. The resulting 130 records (ecotoxicology: n=82; biomedical science: n=48) were taken forward to full-text retrieval. We identified no duplicates in Zotero. Three ecotoxicology full texts could not be retrieved, leaving 127 for eligibility assessment.

**Fig. 1:**
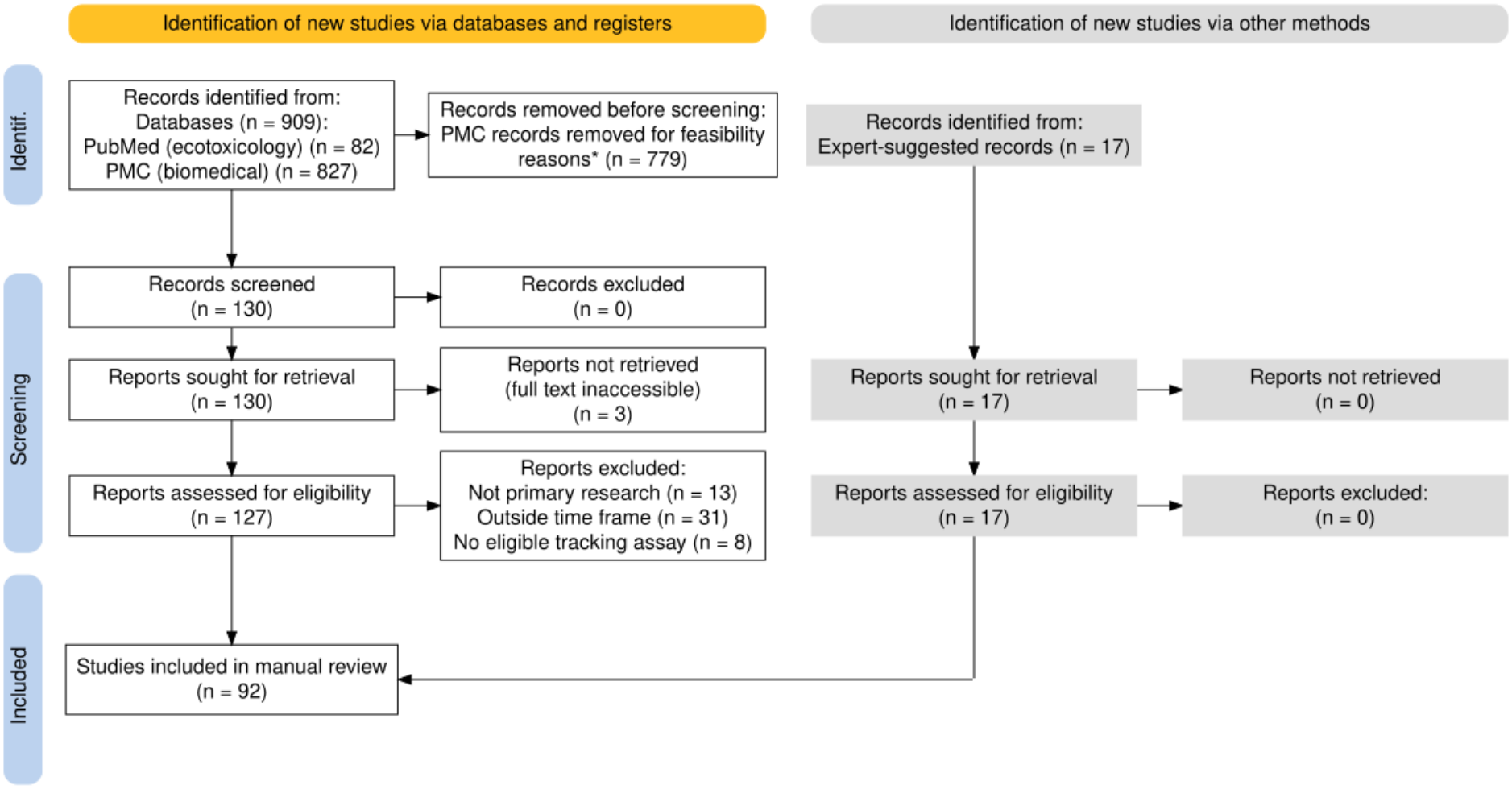
Study selection flow diagram for the manual review. Records were identified via PubMed (ecotoxicology) and PMC (biomedical science), supplemented by expert-suggested records. *PMC search returned 827 records; 48 were selected for screening based on relevance ranking and recency to ensure feasibility.

**Fig. 2:**
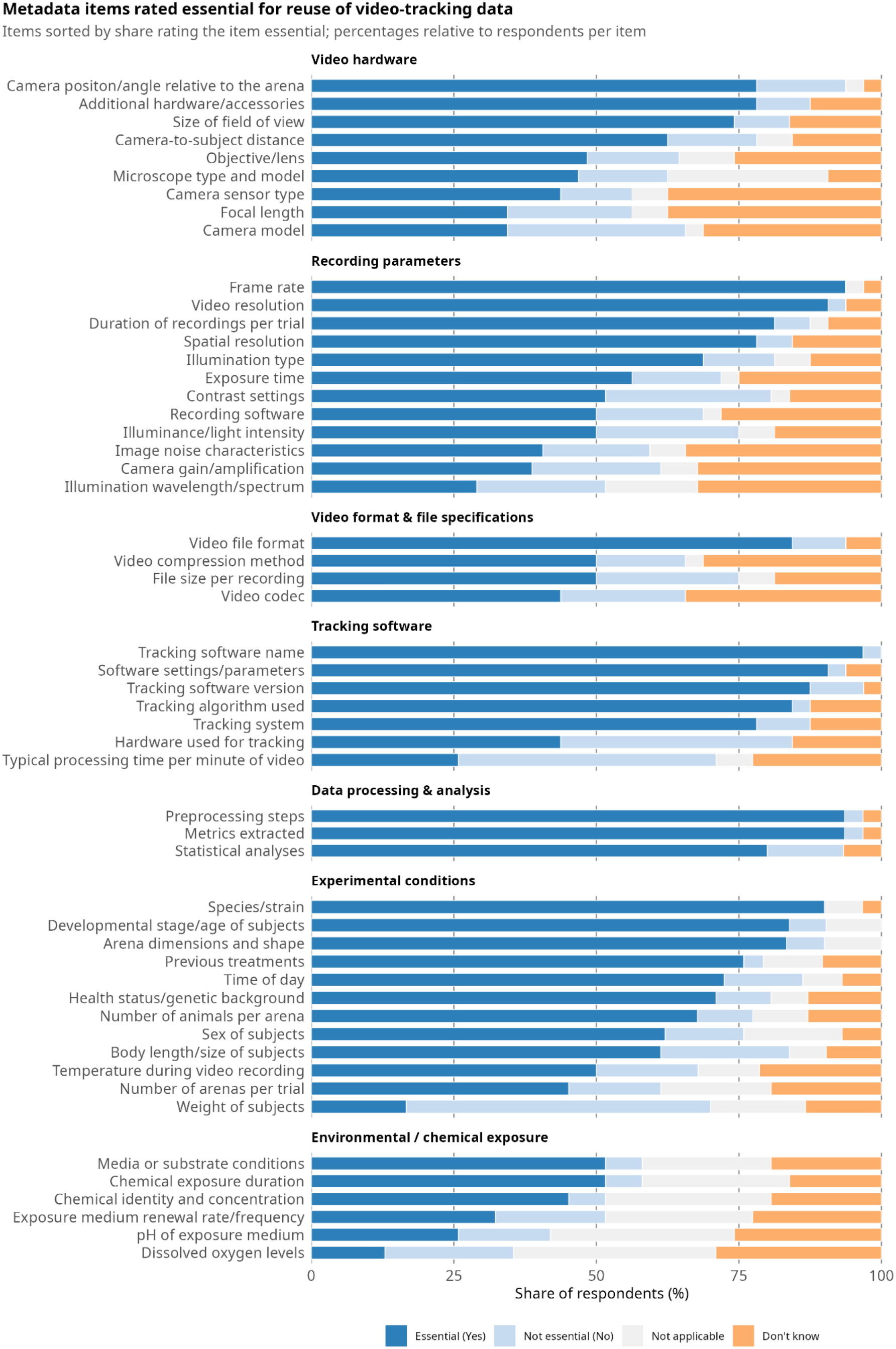
Perceived essentiality of metadata items for the reuse of video-tracking data, grouped by the seven metadata categories used in the survey (video hardware, recording parameters, video format and file specifications, tracking-software details, data processing and analysis, experimental conditions, and environmental or chemical exposure). Each horizontal bar shows the full distribution of responses to the question of whether a given item is essential for reuse, with segments indicating the proportion rating the item as essential (“Yes”), not essential (“No”), not applicable, “Don’t know”, and non-response (“No answer”). Percentages are expressed relative to the item total (n = 37), which includes non-response. Within each category, items are ordered from the highest to the lowest share of “Yes” responses. High proportions of “Don’t know” responses—most visible among optical and camera-level parameters and environmental or chemical-exposure items—indicate greater uncertainty about the relevance of those items.

**Fig. 3:**
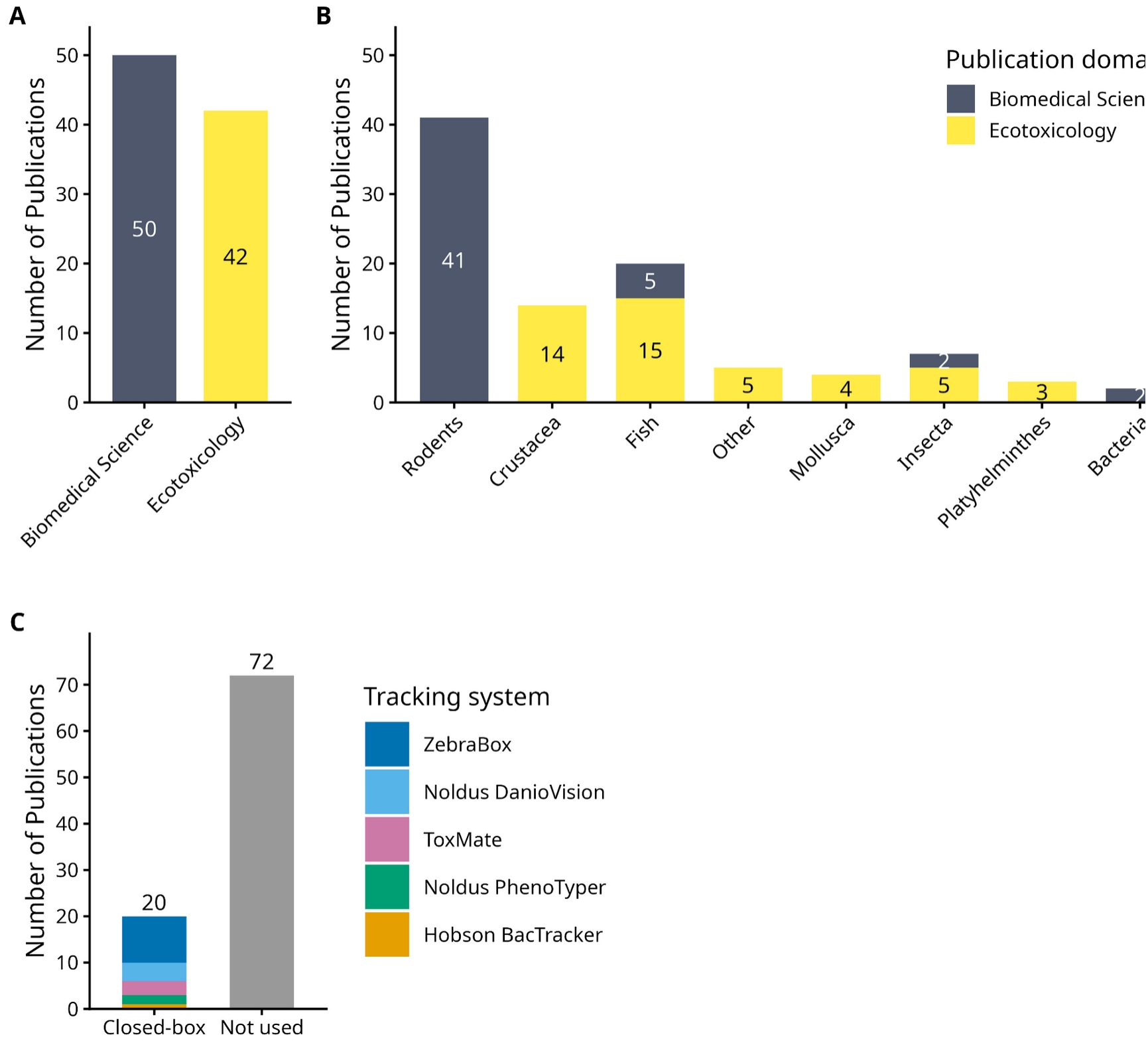
Overview of the final set of included publications. A) Disciplinary composition: ecotoxicology (n = 42) and biomedical science (n = 50). Numbers indicate the count of papers per discipline. B) Experimental organisms classified into taxonomic/functional groups, shown as stacked bars by domain. A single publication could contribute to multiple groups; each publication was counted at most once per group. Groups with fewer than two publications were pooled as ‘Other’. C) Use of commercial closed-box video tracking systems (n = 20) compared to studies not employing such systems (n = 72). Within the closed-box category, individual systems are shown as stacked segments; numbers indicate the count of papers per system.

Of the 127 retrieved full texts, 52 were excluded: 13 did not present original data (reviews, meta-analyses, or purely theoretical/computational work), 31 fell outside the predefined publication window (see Section 3.3), and 8 did not use automated video-based tracking.

This resulted in 75 database-derived articles: 34 in ecotoxicology and 41 in biomedical science. In addition, experts suggested 17 further papers (ecotoxicology: n=8; biomedical science: n=9; published between 2000 and 2025).

Fig. 1 shows the full selection process as a PRISMA flow diagram. Table 2 breaks this down separately for the ecotoxicology and biomedical strands. The extracted metadata for all included studies are available in extraction_table.xlsx in the Zenodo repository (see Data Availability).

**Table 2.** Study selection for the ecotoxicology and biomedical branches of the literature review, from database identification through screening, full-text assessment, and expert-suggested additions, to the final set of 92 articles (42 ecotoxicology, 50 biomedical science).

|  | **Ecotoxicology** | **Biomedical science** | **Total** |
|---|---|---|---|
| **Database source** | PubMed | PMC | NA |
| **Records identified** | 82 | 827 | 909 |
| **Removed for feasibility reasons** | 0 | 779 | 779 |
| **Records taken to full-text retrieval** | 82 | 48 | 130 |
| **Full texts not retrieved** | 3 | 0 | 3 |
| **Full texts assessed for eligibility** | 79 | 48 | 127 |
| **Excluded: no original data** | 7 | 6 | 13 |
| **Excluded: outside publication window** | 31 | 0 | 31 |
| **Excluded: no automated video tracking** | 7 | 1 | 8 |
| **Included from databases** | 34 | 41 | 75 |
| **Added via expert suggestion** | 8 | 9 | 17 |
| **Final included set** | 42 | 50 | 92 |

### 5.2 Expertise and tracked organisms

#### Survey

The community survey collected respondents from different scientific fields. Out of 51 respondents, 20 (39%) identified their primary research field as biomedical, 10 (20%) as data science/computational biology, 8 (16%) as ecotoxicology, and 8 (16%) as biological sciences outside ecotoxicology and biomedicine. Most respondents were affiliated with academic institutions (39/46, 85%). Respondents could select multiple options for the organisms they primarily track and for the research workflow stages in which they are involved. Vertebrates were the most commonly tracked organisms (32/48, 67%), followed by invertebrates (12/48, 25%). A further 10/48 (21%) tracked cell cultures or in-vitro models. When asked which stages of the research workflow they are actively involved in, most respondents reported involvement in several stages. The most frequent selections were statistical analysis and interpretation (38/49, 78%), manuscript writing and publication (33/49, 67%), post-tracking data processing (32/49, 65%), and experimental data collection (30/49, 61%), followed by behavioral tracking (27/49, 55%), data sharing or repository submission (26/49, 53%), and video acquisition (23/49, 47%).

#### Literature

Rodents were the most frequently used organisms (n=41), followed by fish (n=20), predominantly by zebrafish larvae (n=18). The remaining studies used a broad range of invertebrates: crustaceans (n=14), insects (n=7), molluscs (n=4), platyhelminths (n=3), and a set of other taxa (n=5) (Fig. 3B). Biomedical studies relied almost entirely on rodents and zebrafish. Ecotoxicology studies drew on a wide range of invertebrates, including crustaceans, insects, and molluscs. This distribution follows directly from our search strategy: by combining research-field and taxon-specific terms, we deliberately targeted these organisms, so other taxa were unlikely to appear.

### 5.3 Reporting tracking information, video acquisition parameters, and experimental conditions

#### Survey

We asked participants which metadata they consider essential for reuse of video-tracking data (Fig. 2). Tracking-software metadata received the strongest overall support: software name was rated essential by 97% of respondents (30/31), software settings/parameters by 91% (29/32), tracking software version by 88% (28/32), tracking algorithm by 84% (27/32), and tracking system by 78% (25/32).

Data-processing details were also rated highly. Preprocessing steps and extracted metrics each reached 94% (29/31). Statistical analyses reached 80% (24/30). Among recording parameters, frame rate was the single most consistently selected item at 94% (30/32), followed by video resolution at 91% (29/32). Recording duration per trial was selected by 81% (26/32). Spatial resolution was selected by 78% (25/32), and illumination type by 69% (22/32).

Within experimental conditions, species/strain received one of the strongest ratings (27/30, 90%), followed by developmental stage/age (26/31, 84%), and arena dimensions and shape (25/30, 83%). Previous treatments/interventions were rated essential by 22/29 respondents (76%), health status/genetic background by 22/31 respondents (71%). Body length/size (19/31, 61%) and sex of subjects (18/29, 62%) fell in the middle, whereas weight of subjects was rated essential by only 5/30 respondents (17%).

#### Literature

In line with the survey, where tracking software was rated among the most essential metadata, software was reported or could be derived from the closed-box system in all 92 screened studies. Integrated commercial closed-box systems (i.e. vendor-supplied solutions combining a dedicated arena with proprietary acquisition and tracking software) were used in 20 studies: ZebraBox (n = 10), the Noldus DanioVision tracking system (n = 4), ToxMate (n = 3), the Noldus PhenoTyper (n = 2), and Hobson BacTracker (n=1). All remaining studies (n=72) used non–commercial systems approaches, such as open source tracking software (e.g. DeepLabCut^21^, SLEAP^22^) or custom/in-house tracking implementations, or they did not report the use of a commercial box-based system (Fig. 3C).

Among acquisition parameters, recording duration was the most consistently reported (n=75), followed by illumination type (n=59) and recording software (n=50). Frame rate was reported in only 39 studies. This contrasts with the survey, where respondents rated it among the most essential parameters for data reuse (94%, Fig. 2 in comparison to Fig. 4C). Video resolution was reported in 26 studies, while contrast, noise and gain were reported in 24, 19, and 14 studies, respectively. Video compression was the least reported acquisition parameter (n=2). Total frame count was explicitly stated in only 6 studies. However, it could be calculated from the reported combination of frame rate and recording duration in 23 studies. It remained unrecoverable in the remaining 63 studies (Fig. 4C).

**Fig. 4:**
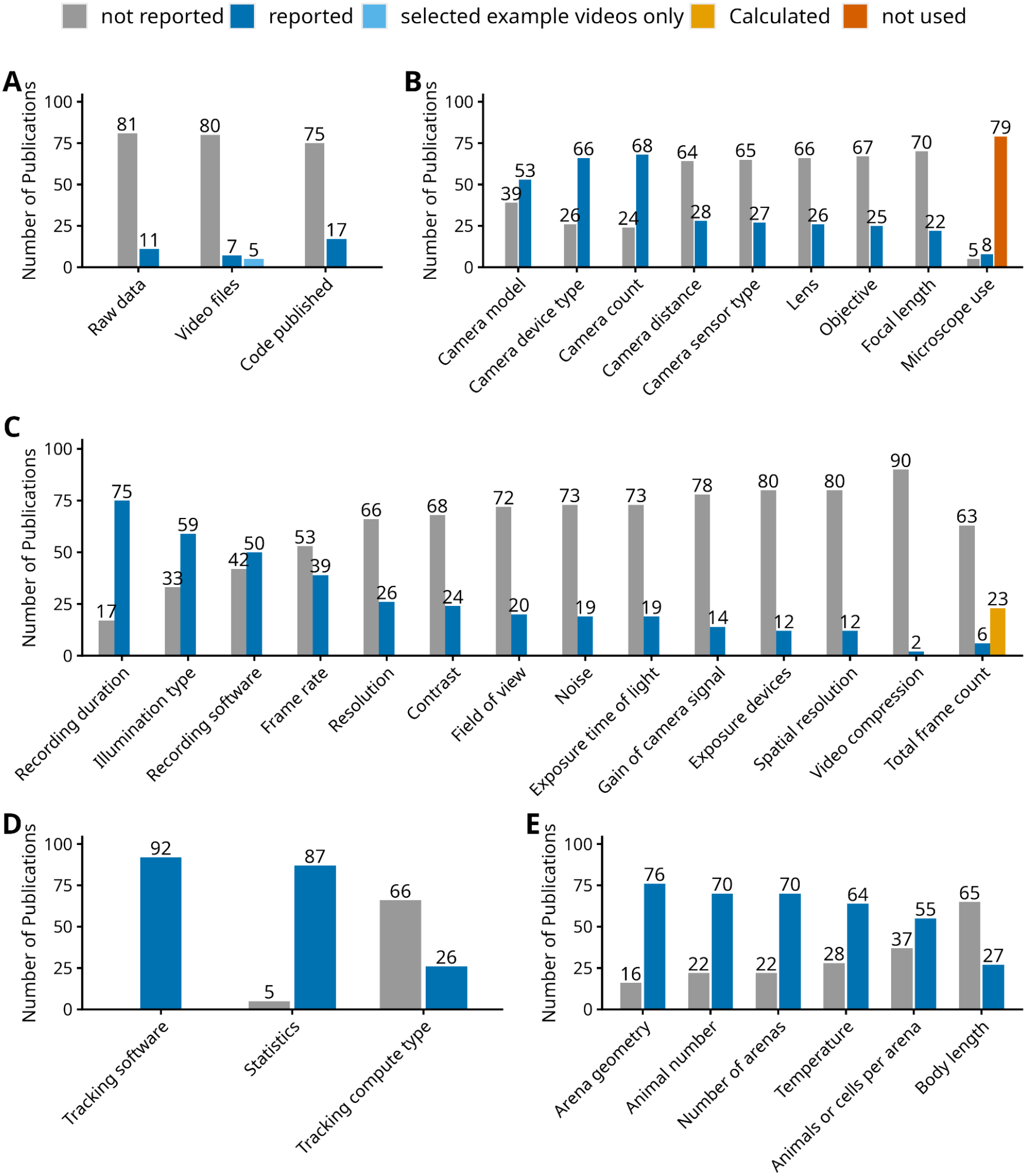
Reporting frequencies of video tracking assay (VTA) metadata across 92 manually screened studies. Each bar shows the number of studies reporting (yellow) or not reporting (dark grey) a given parameter. Parameters are grouped by metadata category. A) Data sharing and code availability: raw data publication status, analysis code availability, and video file sharing (full recordings vs. selected example videos only). B) Video hardware: camera-related parameters ranging from broadly reported identifiers (camera count, device type) to rarely reported optical specifications (focal length, sensor type). For studies using commercial closed-box tracking systems (n = 20), hardware parameters were coded as reported when specifications could be attributed to the system identity rather than explicit author statements (see Methods). C) Acquisition parameters: recording settings including duration, illumination type, frame rate, and resolution, as well as technical image parameters (contrast, gain, noise, video compression). Total frame count is shown with three subcategories: explicitly stated, calculable from reported frame rate and duration, and absent. D) Tracking and analysis: tracking software, downstream statistical analysis pipeline, and compute type. E) Experimental metadata: arena geometry, animal number, number of arenas, temperature, animals or cells per arena, and body length. For parameters that are conditionally applicable (e.g., microscope objective, body length), non-reporting may reflect inapplicability rather than a documentation gap (see Methods)

Experimental conditions were generally reported in a larger share of studies than technical descriptors (Fig. 4E vs. Fig. 4B–C): arena geometry was reported in 76 studies, animal number and the number of arenas in 70 each, and recording temperature in 64. By contrast, most hardware and acquisition descriptors were reported far less often.

### 5.4 Reporting video hardware and its specifications

#### Survey

Optical and camera-level specifications such as camera sensor type (14/32, 44%), camera gain (12/31, 39%), and focal length (11/32, 34%) were associated with lower endorsement and higher uncertainty (“Don’t know”, orange bar in Fig. 2).

#### Literature

Reporting frequencies for video hardware metadata varied substantially in the literature (Fig. 4B). Universally applicable items were most consistently documented: camera count was noted in 68 studies, camera device type in 66, and camera model in 53 studies. Microscope use was explicitly stated in 8 studies; in a further 79 studies, the use of a microscope could be excluded based on the experimental organism and setup, while 5 studies remained ambiguous. More specific optical details were reported far less frequently (i.e. camera distance in 28 studies, camera sensor type in 27, lens in 26, objective in 25, and focal length in 22) indicating that studies routinely identified the imaging system but rarely characterized its optical configuration.

### 5.5 Data sharing and video formats

#### Survey

In the third section of the survey, we asked participants whether they publish raw video files alongside their publications. Of those who reached this question (n=25), 40% (10/25) reported never publishing raw videos, 44% (11/25) sometimes, and 12% (3/25) always; further 4% (1/25) reported not retaining raw videos. Tracking data were shared more frequently: 16% of respondents (4/25) reported never publishing tracking data, 44% (11/25) sometimes, and 32% (8/25) always, further 8% (2/25) reported not retaining tracking data. Among those depositing data, Zenodo was the most frequently named repository for both raw videos at 77% (10/13) and tracking data at 67% (12/18). Journal supplementary materials (6/13 for raw videos and 5/18 for tracking data) and institutional repositories (4/13 for raw videos and 5/18 for tracking data) were also commonly used for both data types.

#### Literature

According to our literature review, raw video files were rarely shared. Only 12 of 92 studies made videos available: 7 that provided full video files, and 5 shared only selected example videos. The remaining 80 studies did not share video files (Fig. 4A). Where videos were shared, they were most often placed in supplementary materials (n=5). Single instances appeared in BioStudies, Bitbucket, Figshare, Google Drive, Open Science Framework (OSF), and Zenodo (Fig. 5D). Video file format was reported in 17 studies, however, only 12 of these studies also published video files. The remaining 5 studies mentioned a video format without providing the recordings. Used video file formats were most frequently MP4 (n=11), followed by AVI (n=3), and MOV, MTS/AVI, and ZIP archived MP4 (n=1 each; Fig. 5C). Only 11 of 92 studies published raw tracking data, meaning direct tracking-output files rather than source recordings. The remaining 81 studies published no raw tracking data. CSV was the most common format, either as standalone files (n=4) or within ZIP archives (n=3), followed by XLSX (n=3) and TXT (n=1; Fig. 5A). Repositories were used sparingly: Figshare, GoogleDrive, the (OSF), and Zenodo were each used in 2 studies, Bitbucket and GitHub each hosted 1, and 1 study provided raw data in the supplementary materials (Fig. 5B).

**Fig. 5:**
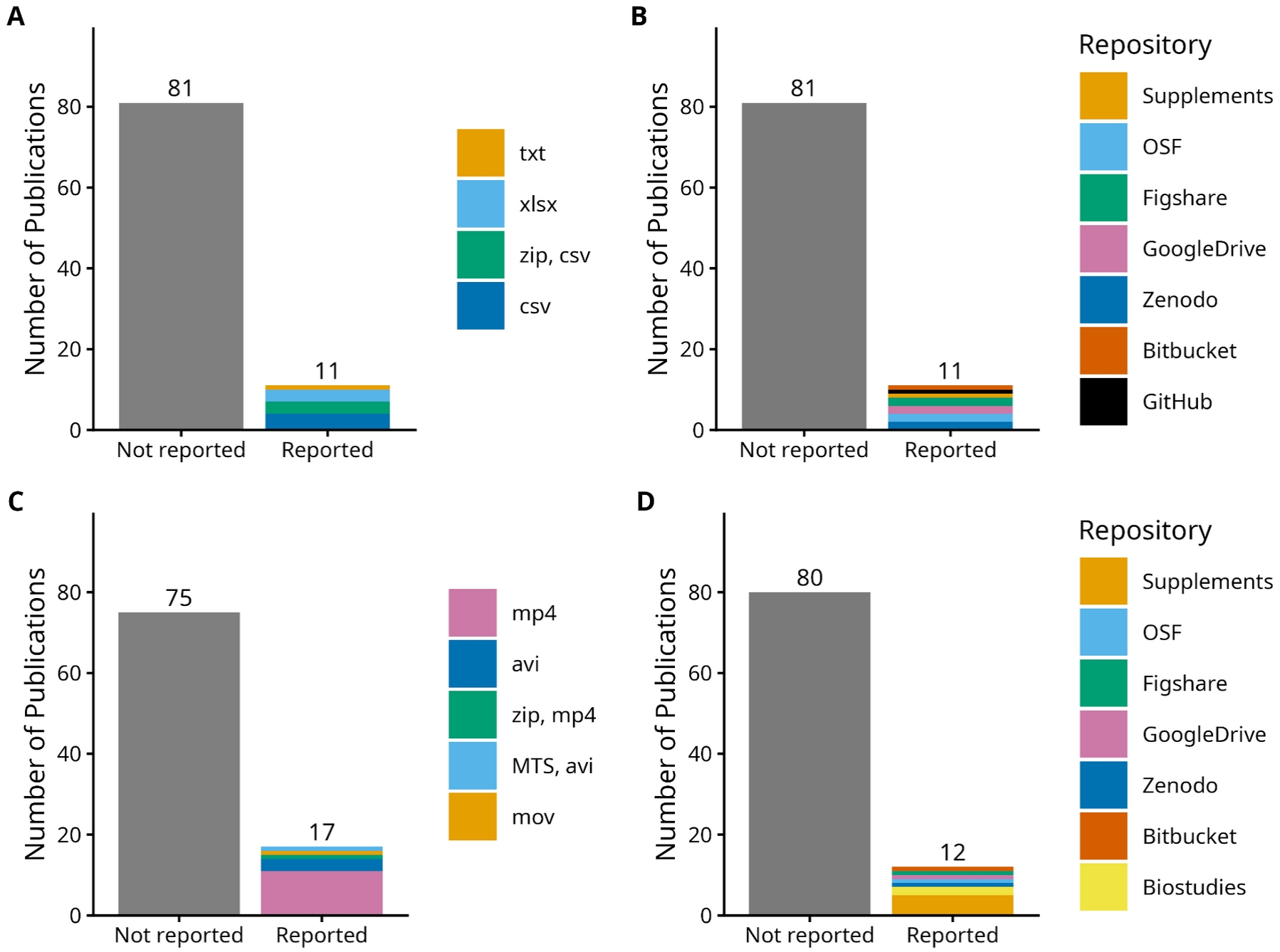
Reporting of raw data and video file formats and repositories in the manually screened papers. Counts are based on 92 manually screened studies. (A) Reported formats of published raw data. (B) Repositories or locations used for published raw data. (C) Reported formats of video files, including studies that shared only selected example videos and studies that reported video file formats without making the video files themselves available. (D) Repositories or locations used for published video files. For visualization, records indicating deposition in both a public repository and supplementary materials were assigned to the repository category; co-deposition in supplementary materials is described in the main text

Analysis code was available in 17 studies, whereas 75 studies did not report available code.

### 5.6 Reporting barriers and practices

#### Survey

The final section of the survey asked respondents about the barriers they face in documenting and sharing metadata, their use of reporting guidelines, and the measures they considered most likely to improve reporting practices. For barriers to metadata documentation, time and effort required to organize and document information and file size or storage costs were rated as most severe. 22% (5/23) of respondents rated time and effort as a major barrier and 48% (11/23) as moderate. File size was rated a major barrier by 27% (6/22) and moderate by 14% (3/22). For barriers to raw-video sharing, file size or storage costs were rated most severe: a major barrier for 48% (12/25) and moderate for 16% (4/25). When asked whether they follow any standardized guidelines for metadata reporting, most respondents (96%, 24/25) did not. A single respondent reported using the Neurodata Without Borders (NWB) data standard (Table 3), naming specifically its pose-estimation extension ndx-pose. When asked how often insufficient metadata had hindered reproduction of video-tracking studies, 27% of respondents (7/26) reported encountering this sometimes, and 12% (3/26) often or very often; half (13/26) had never attempted such reproduction. When asked which measures would make metadata reporting easier (multiple selections permitted), respondents most often selected automated metadata-extraction tools (20/27, 74%), clear journal requirements or checklists (20/27, 74%), community-developed guidelines or best practices (19/27, 70%), and standardized templates (18/27, 67%).

**Table 3:** Metadata standards, data standards, guidelines, and ontologies evaluated for their applicability to video tracking assay (VTA) metadata. Resources are grouped by type and compared in terms of domain, applicability to VTA metadata, key strengths, and principal limitations. VTA applicability ratings reflect the degree to which each resource addresses the combined technical, experimental, and biological metadata requirements of a VTA study without modification or extension.

| **Standard / Ontology** | **Domain** | **VTA applicability** | **Key strengths** | **Limitations for VTAs** |
|---|---|---|---|---|
| ***Standards*** |  |  |  |  |
| **BIDS** (data standard) | Neuroimaging / behavioral experiments | Moderate | Standardised structure, extensible metadata | No controlled vocabulary for hardware or acquisition |
| **Dublin Core** (metadata standard) | General digital resources | Low | Universal interoperability | Too generic for experiments |
| **EBUCore** (metadata standard) | Broadcasting / media archiving | Low | Rich audiovisual descriptors | No experimental semantics |
| **MIFA** (metadata framework) | Bioimage AI datasets | Moderate | FAIR-aligned study- and image-level metadata | No fields for tracking software, acquisition hardware, or experimental conditions |
| **MPEG-7** (multimedia standard) | Audiovisual content analysis | Low | Spatiotemporal video features | No biological context |
| **NWB** (data standard) | Neurophysiology / behavioral neuroscience | Moderate | Unified container for subject, session, and behavioral trajectory data | No defined fields for camera hardware or acquisition |
| **OME-XML** (image standard) | Microscopy | Moderate | Strong acquisition provenance for microscopy | Designed for static images, not video; hardware vocabulary microscopy-specific |
| **PBCore** (metadata standard) | Broadcast media | Low | Controlled audiovisual metadata structure | No experimental metadata |
| **REMBI** (metadata guideline) | Biological imaging | Moderate–High | Comprehensive bioimaging framework | Microscopy-focused, no support for VTA tracking metadata |
| **Shotton et al., 2002** (semantic model) | Biological video analysis | Moderate | Early semantic video framework | Not standardised or maintained beyond prototype stage |
| ***Ontologies*** |  |  |  |  |
| **ChEBI** | Chemical biology | Moderate | Unambiguous chemical annotation | No hardware, acquisition, or experimental structure |
| **EDAM** | Bioinformatics/bioimaging | Moderate | Software + workflow annotation | Limited biological context |
| **EFO** | Experimental variables | Moderate | Standardised experimental factors | No video/tracking semantics |
| **NBO** | Behavioral neuroscience | Low | Controlled vocabulary for behavioral phenotypes | No hardware, experimental, or acquisition metadata |
| **OBI** | Biomedical investigations | Moderate | Experimental process coverage including hardware terms | Hardware terms too generic, no acquisition metadata |
| **PATO** | Phenotypes | Low | Cross-species phenotype formalism | No hardware, acquisition, or experimental metadata |
| **W3C Media Ontology** | Multimedia metadata | Low–Moderate | Covers frame rate, resolution, duration, format, compression | No experimental or biological context |

#### Literature

This lack of standardization was mirrored in the published record. Studies reported video-tracking metadata almost exclusively as free text in the Methods section (n=81). Nine studies additionally used supplementary materials, two used the Nature Reporting Summary, and one each used a figure or a figure description. Where supplementary files or the Nature Reporting Summary were used, these comprised unstructured formats: PDF (n=8), DOCX (n=2), and XLSX (n=1). No study provided video metadata in a structured, machine-readable format such as JSON or XML. No single study reported the full set of parameters in our extraction schema, and incomplete reporting was distributed broadly across the studies rather than confined to a few.

## 6. DISCUSSION

Our survey and literature analysis provide valuable first insights into how VTA metadata are reported in practice, while acknowledging some inherent limitations (a modest sample size, potential self-selection bias among respondents, single-reviewer metadata extraction, and a relevance-ranked sample of the biomedical literature). The survey indicated that reporting tracking software and experimental conditions is common practice among respondents, which is consistent with our literature analysis, where experimental conditions such as arena geometry and animal number were among the better-reported parameters (Fig.2, Fig.4). Tracking software was reported in all 92 studies. This reflects our search strategy, which included software-related terms. However, for proprietary or closed-source tracking systems, software versions and technical specifications may be unreported and inaccessible to researchers.

We observed discrepancies between what researchers perceive as important and what is actually shared. In particular, detailed hardware information is frequently not reported, creating a notable obstacle to reproducibility, as illustrated in Fig.2. Frame rate and resolution were rated essential by most survey respondents yet reported in fewer than half of the studies. Other acquisition parameters such as contrast, noise, and camera gain were rated essential less often in the survey and also rarely reported in the literature. Although these parameters were rated essential by fewer respondents, both our own literature analysis and prior work ^4,23^ show that acquisition settings can substantially affect measurement precision and tracking accuracy. Their importance may therefore be underappreciated in current practice, and we strongly advocate for reporting them. Similarly, technical settings such as video compression pose a significant risk to data integrity and comparability because they may cause information loss^24^. In our literature review, however, video compression was documented in just two studies. Incomplete reporting was not limited to a few studies but occurred across nearly all of the studies we examined, and no study reported the full set of parameters in our extraction schema. This suggests that incomplete metadata reporting is a widespread problem that should be addressed by a shared reporting standard.

The manual effort required to document metadata was identified as the primary barrier. Although researchers express willingness to adopt existing metadata standards, reporting still relies on free-text within the methods section. Consistent with this, we found no evidence that metadata were linked to controlled vocabularies, ontologies, or dataset-level persistent identifiers. Such semantic annotations would be a prerequisite for machine-actionable, FAIR-compliant reporting. This restricts VTA data reuse, and respondents most often identified standardized guidelines, community checklists, and automated extraction tools as the measures that would most improve reporting.

To our knowledge, several standards can potentially be used for reporting VTA data (Table 3) with several tiered approaches already employed in microscopy metadata frameworks providing a useful model^25,26^. A notable example has already been applied in the behavioral ecotoxicology domain through the EthoCRED framework, which distinguishes mandatory reporting requirements from supplementary reliability criteria^16^, illustrating that tiered reporting is an accepted model in adjacent areas. Other existing reporting schemas only cover subsets of the requirements of VTA research. General and audiovisual standards (Dublin Core, MPEG-7, EBUCore, PBCore)^27–30^ capture bibliographic or technical video properties but lack any biological or experimental context, while scientific imaging standards (OME-XML, REMBI, MIFA)^26,31^ and neuroscience/behavioral standards (NWB, BIDS)^32,33^ each cover parts of the pipeline but remain rooted in microscopy, neurophysiology, or human neuroimaging. Even an early model developed specifically for biological video analysis^34^ was never maintained beyond a prototype stage. Moreover, it was designed to describe the content of videos, such as which objects and events appear and when, rather than the experimental, hardware, and acquisition metadata examined here, which it treated as outside its scope. Relevant ontologies (OBI^35^, NBO^36^, PATO^37^, EFO^38^, ChEBI^39^, EDAM^40^, W3C Media^41^) each cover only a single aspect of VTA data, e.g., chemical exposures (ChEBI), behavioral phenotypes (NBO), or video properties (W3C Media). Crucially, none provides adequate acquisition or hardware metadata central to VTAs. However, none of these standards has yet been integrated into a unified, interoperable framework that captures the complete VTA workflow from experimental design through video acquisition and tracking.

Finally, sharing data on public repositories also seems to be a limiting factor for scientists. The continued reliance on journal supporting information for data deposition is especially problematic, because supplementary files are typically not independently indexed, lack persistent identifiers, and are not machine-actionable^15,42^. Zenodo was the most frequently named repository, which is a positive sign for open data sharing and reuse. However, it also highlights the lack of a dedicated, structured, and easily accessible community platform for VTA data that could provide domain specific validation and metadata templates. Surprisingly, the two major repositories for microscopy and video data depositions (namely the BioImage Archive (BIA^43^) and Image Data Resource (IDR^44^) were not used or cited in any of the manuscripts. These repositories allow standardized metadata to be added to the uploaded dataset (e.g., REMBI), although they are still not specialized for VTA reporting. Research in the biodiversity domain has demonstrated that generalist repositories often fall short of domain-specific information needs, as researchers tend to use generic metadata elements rather than more detailed, field-specific schemas^42^.

A potential solution to deliver the video data together with metadata is to move towards self-contained data packages, in which video files, tracking outputs, metadata records, and analysis code are bundled under a common persistent identifier and deposited in a suitable repository. Such packages follow the concept of FAIR Digital Objects^45^ and would represent a major structural improvement over current practice. Whether this takes the form of ZARR^46^, RO-Crates^47^, Neurodata Without Borders (NWB) files^33^, BIDS-structured datasets^32^, or a further VTA-specific container format is a question for community discussion. The case for structured, co-deposited data packages is supported by evidence that metadata quality in repositories directly affects the findability and reusability of scientific datasets^42^.

## 7. CONCLUSIONS

Our findings show that metadata are often incompletely reported in studies using video tracking assays, partly because the field still lacks a minimal reporting standard. Raw data are also rarely shared, which makes it difficult to reuse data or reproduce results. We therefore see two key steps for the community, (1) agreeing on an accessible minimal metadata standard and (2) making the deposition of raw data in public repositories common practice. Together, these steps would bring video tracking research closer to the FAIR principles.

Researchers seem to be generally willing to adopt VTA metadata standards but currently lack both knowledge of existing schemas and public infrastructure for sharing data according to the FAIR principles. Furthermore, the reviewed standard landscape confirms a structural gap: the VTA community is neither well served by any single existing standard nor supported by an integrated multi-standard framework. This does not argue for the construction of an entirely new standard. Instead, it points to the need for a VTA-specific metadata profile that extends and connects existing frameworks. This approach aligns with common practices in FAIR data initiatives, where core schemas with extensible, domain-specific elements are encouraged^48^. We believe that a community-endorsed minimal metadata specification structured as a tiered checklist would provide VTA researchers with a clear, low-overhead reference for reporting. A tiered structure also accommodates the diversity of VTA research: a common core would apply to all video-tracking studies, while field- or organism-specific parameters, such as chemical exposure or developmental stage, would be required only where relevant. Defining and validating such a specification, including the precise assignment of parameters to tiers, is beyond the scope of this review and is the subject of ongoing work.

Furthermore, adopting automated tools that generate machine-readable companion files directly from the analysis pipeline would make currently inaccessible metadata interoperable without requiring major changes to existing publishing workflows. This is technically feasible with existing infrastructure and requires community agreement on field definitions, software integration and community adoption. These include training on extracting and reporting metadata, greater awareness of its benefits, and appropriate reporting requirements by journals, as already established in other fields through named minimum-information guidelines such as MIQE for quantitative PCR^49^ and reporting checklists for microscopy^50^. A comparable community-endorsed checklist for video tracking assays could play the same role, and developing one is a natural next step.

## Data Availability

The data supporting this study are openly available in Zenodo. The dataset comprises the full metadata extraction table for the manually screened papers, an accompanying README defining all variables and coding rules, a compressed summary of the extraction table, and the community survey results: Bredemeyer, S., Metadata extraction and survey data for a review of reporting practices in video tracking assays, Zenodo, https://doi.org/10.5281/zenodo.23989864 (2026). Search strings for the PubMed and PMC queries are provided as Supplementary Note 1.

## Code Availability

The code used to generate the figures and to construct the PubMed and PMC search strings is available at https://codebase.helmholtz.cloud/steffi.bredemeyer/bestmeta-reviewcode. An archived snapshot at the time of publication is deposited in Zenodo: Bredemeyer, S., Code for a review of metadata reporting practices in video tracking assays, Zenodo, https://doi.org/10.5281/zenodo.24163053(2026).

## AI Declaration Usage

During the preparation of this manuscript, the authors used AI-based tools (Perplexity. Claude Sonnet 4.6, Sonnet 5, Opus 4.8 and GPT-5.4) for coding, writing documentation, literature searches, drafting text and proofreading the manuscript. The tools were not used to generate or analyze data, nor to determine the statistical methods. All outputs were reviewed, verified, and edited by the authors, who take full responsibility for the content of the manuscript.

## Author Contributions

Conceptualization, M.N.K., R.M; Methodology, S.B., I.E.-R., M.N.K., R.M., D.S., S.S., and N.K.; Investigation, S.B. and M.N.K.; Data curation, S.B.; Formal analysis, S.B.; Software, S.B.; Validation, S.B.; Funding acquisition, M.N.K., R.M., S.S., N.K. and D.S.; Writing – original draft, S.B.; Writing – review & editing, S.B., I.E.-R., M.N.K., R.M., D.S., S.S., and N.K.; Visualization, S.B.; Supervision, R.M. and D.S.; Project administration, S.B., M.N.K., D.S. and R.M. All authors reviewed and approved the final manuscript.

## Acknowledgement

We thank Johann Wurz for critically reading the manuscript and for helpful suggestions that improved it.

## Supplements

Supplementary Note 1: search strings for PMC and Pubmed query https://syncandshare.desy.de/index.php/f/847753589

