## Supplementary Note 1 for "Current practices and barriers in metadata reporting for video tracking assays"

### Supplementary Note 1. Database search strings

The following search strings were used to query PubMed (ecotoxicology) and PMC (biomedical science) on 12/11/2025 and 06/01/2026, respectively. The PubMed string was adapted from the EthoCRED framework (Bertram et al., 2025) and extended with technical terms for video tracking and video-tracking software. Search terms are shown exactly as submitted; straight quotation marks (“) must be preserved for the strings to run correctly.

### 1. Search string — VTAs in ecotoxicology (PubMed)

```
(("behav*"[Title/Abstract] OR "behav*"[MeSH Terms]) OR
("personalit*"[Title/Abstract] OR "personalit*"[MeSH Terms]) OR
("courtship*"[Title/Abstract] OR "courtship*"[MeSH Terms]) OR ("parental
care"[Title/Abstract] OR "parental care"[MeSH Terms]) OR ("maternal
care"[Title/Abstract] OR "maternal care"[MeSH Terms]) OR ("paternal
care"[Title/Abstract] OR "paternal care"[MeSH Terms]) OR
("mating"[Title/Abstract] OR "mating"[MeSH Terms]) OR ("mate
choice"[Title/Abstract] OR "mate choice"[MeSH Terms]) OR ("mate
selection"[Title/Abstract] OR "mate selection"[MeSH Terms]) OR ("mate
attract*"[Title/Abstract] OR "mate attract*"[MeSH Terms]) OR
("spawn*"[Title/Abstract] OR "spawn*"[MeSH Terms]) OR
("cuckold*"[Title/Abstract] OR "cuckold*"[MeSH Terms]) OR
("nest*"[Title/Abstract] OR "nest*"[MeSH Terms]) OR
("predat*"[Title/Abstract] OR "predat*"[MeSH Terms]) OR
("antipredat*"[Title/Abstract] OR "antipredat*"[MeSH Terms]) OR ("anti-
predat*"[Title/Abstract] OR "anti-predat*"[MeSH Terms]) OR
("escap*"[Title/Abstract] OR "escap*"[MeSH Terms]) OR
("burrow*"[Title/Abstract] OR "burrow*"[MeSH Terms]) OR
("cryptic"[Title/Abstract] OR "cryptic"[MeSH Terms]) OR
("hiding"[Title/Abstract] OR "hiding"[MeSH Terms]) OR
("shelter*"[Title/Abstract] OR "shelter*"[MeSH Terms]) OR
("forag*"[Title/Abstract] OR "forag*"[MeSH Terms]) OR
("feed*"[Title/Abstract] OR "feed*"[MeSH Terms]) OR
("hunt*"[Title/Abstract] OR "hunt*"[MeSH Terms]) OR
("provision*"[Title/Abstract] OR "provision*"[MeSH Terms]) OR
("aggress*"[Title/Abstract] OR "aggress*"[MeSH Terms]) OR
("schooli*"[Title/Abstract] OR "schooli*"[MeSH Terms]) OR
("shoal*"[Title/Abstract] OR "shoal*"[MeSH Terms]) OR
("social*"[Title/Abstract] OR "social*"[MeSH Terms]) OR
("affiliat*"[Title/Abstract] OR "affiliat*"[MeSH Terms]) OR
("defen*"[Title/Abstract] OR "defen*"[MeSH Terms]) OR
("contest"[Title/Abstract] OR "contest"[MeSH Terms]) OR
("dispers*"[Title/Abstract] OR "dispers*"[MeSH Terms]) OR
("migrat*"[Title/Abstract] OR "migrat*"[MeSH Terms]) OR
("swim*"[Title/Abstract] OR "swim*"[MeSH Terms]) OR
("locomot*"[Title/Abstract] OR "locomot*"[MeSH Terms]) OR
("move*"[Title/Abstract] OR "move*"[MeSH Terms]) OR ("activity
level*"[Title/Abstract] OR "activity level*"[MeSH Terms]) OR
("exploration"[Title/Abstract] OR "exploration"[MeSH Terms]) OR
("anxiety"[Title/Abstract] OR "anxiety"[MeSH Terms]) OR
("bold*"[Title/Abstract] OR "bold*"[MeSH Terms]) OR
("scototaxis"[Title/Abstract] OR "scototaxis"[MeSH Terms]) OR
("phototaxis"[Title/Abstract] OR "phototaxis"[MeSH Terms]) OR
("thigmotaxis"[Title/Abstract] OR "thigmotaxis"[MeSH Terms]) OR
("learn*"[Title/Abstract] OR "learn*"[MeSH Terms]) OR
("memory"[Title/Abstract] OR "memory"[MeSH Terms]) OR
("cognit*"[Title/Abstract] OR "cognit*"[MeSH Terms])) AND
```

(("animal*"[Title/Abstract] OR "animal*"[MeSH Terms]) OR
("wildlife"[Title/Abstract] OR "wildlife"[MeSH Terms]) OR
("organism*"[Title/Abstract] OR "organism*"[MeSH Terms]) OR
("fish*"[Title/Abstract] OR "fish*"[MeSH Terms]) OR
("amphibia*"[Title/Abstract] OR "amphibia*"[MeSH Terms]) OR
("reptile*"[Title/Abstract] OR "reptile*"[MeSH Terms]) OR
("insect*"[Title/Abstract] OR "insect*"[MeSH Terms]) OR
("invertebrate*"[Title/Abstract] OR "invertebrate*"[MeSH Terms]) OR
("arthropod*"[Title/Abstract] OR "arthropod*"[MeSH Terms]) OR
("echinoderm*"[Title/Abstract] OR "echinoderm*"[MeSH Terms]) OR
("crustacea*"[Title/Abstract] OR "crustacea*"[MeSH Terms]) OR
("mollusc*"[Title/Abstract] OR "mollusc*"[MeSH Terms]) OR
("amphipod*"[Title/Abstract] OR "amphipod*"[MeSH Terms]) OR
("mammal*"[Title/Abstract] OR "mammal*"[MeSH Terms]) OR
("bird*"[Title/Abstract] OR "bird*"[MeSH Terms]) OR
("zooplankton*"[Title/Abstract] OR "zooplankton*"[MeSH Terms]) OR
("daphnia"[Title/Abstract] OR "daphnia"[MeSH Terms]) OR
("zebrafish"[Title/Abstract] OR "zebrafish"[MeSH Terms]) OR
("elegans"[Title/Abstract] OR "elegans"[MeSH Terms]) OR
("*bee*"[Title/Abstract] OR "*bee*"[MeSH Terms]))  AND (("ecotox*"[All
Fields])  AND (("video tracking"[Title/Abstract] OR "video tracking"[MeSH
Terms]) OR ("videotracking"[Title/Abstract] OR "videotracking"[MeSH
Terms]) OR ("video-tracking"[Title/Abstract] OR "video-tracking"[MeSH
Terms]) OR ("video-based tracking"[Title/Abstract] OR "video-based
tracking"[MeSH Terms]) OR ("video-based animal tracking"[Title/Abstract]
OR "video-based animal tracking"[MeSH Terms]) OR ("motion
tracking"[Title/Abstract] OR "motion tracking"[MeSH Terms]) OR ("deep
learning in tracking"[Title/Abstract] OR "deep learning in tracking"[MeSH
Terms]) OR ("movement tracking"[Title/Abstract] OR "movement
tracking"[MeSH Terms]) OR ("automated tracking"[Title/Abstract] OR
"automated tracking"[MeSH Terms]) OR ("automated video
analysis*"[Title/Abstract] OR "automated video analysis*"[MeSH Terms]) OR
("VTAs"[Title/Abstract] OR "VTAs"[MeSH Terms]) OR ("video
microscopy"[Title/Abstract] OR "video microscopy"[MeSH Terms]) OR ("video
metadata"[Title/Abstract] OR "video metadata"[MeSH Terms]) OR ("MPEG-
7"[Title/Abstract] OR "MPEG-7"[MeSH Terms]) OR ("automated behav*
analysis"[Title/Abstract] OR "automated behav* analysis"[MeSH Terms]) OR
("computer vision"[Title/Abstract] OR "computer vision"[MeSH Terms]) OR
("pose estimation*"[Title/Abstract] OR "pose estimation*"[MeSH Terms]) OR
("EthoVision"[Title/Abstract] OR "EthoVision"[MeSH Terms]) OR
("DeepLabCut"[Title/Abstract] OR "DeepLabCut"[MeSH Terms]) OR
("idTracker"[Title/Abstract] OR "idTracker"[MeSH Terms]) OR
("idTracker.ai"[Title/Abstract] OR "idTracker.ai"[MeSH Terms]) OR
("ToxTrac"[Title/Abstract] OR "ToxTrac"[MeSH Terms]) OR ("
ToxMate"[Title/Abstract] OR " ToxMate"[MeSH Terms]) OR
("Tracktor"[Title/Abstract] OR "Tracktor"[MeSH Terms]) OR
("Ctrax"[Title/Abstract] OR "Ctrax"[MeSH Terms]) OR ("video
analysis*"[Title/Abstract] OR "video analysis*"[MeSH Terms]) OR
("behavior tracking"[Title/Abstract] OR "behavior tracking"[MeSH Terms])
OR ("behaviour tracking"[Title/Abstract] OR "behaviour tracking"[MeSH
Terms]) OR ("locomotion tracking*"[Title/Abstract] OR "locomotion
tracking*"[MeSH Terms]) OR ("ZebraBox"[Title/Abstract] OR "ZebraBox"[MeSH
Terms]) OR ("ZebraLab"[Title/Abstract] OR "ZebraLab"[MeSH Terms]) OR
("VAST BioImager"[Title/Abstract] OR "VAST BioImager"[MeSH Terms]) OR
("mp4"[Title/Abstract] OR "mp4"[MeSH Terms]) OR ("avi"[Title/Abstract] OR
"avi"[MeSH Terms]) OR ("vitesse"[Title/Abstract] OR "vitesse"[MeSH
Terms]) OR ("video"[Title/Abstract] OR "video"[MeSH Terms]))) NOT
(("environment* behav*"[Title/Abstract] OR "environment* behav*"[MeSH
Terms]) OR ("chem* behav*"[Title/Abstract] OR "chem* behav*"[MeSH Terms])
OR ("part* behav*"[Title/Abstract] OR "part* behav*"[MeSH Terms]) OR
("human* behav*"[Title/Abstract] OR "human* behav*"[MeSH Terms]) OR
("consum* behav*"[Title/Abstract] OR "consum* behav*"[MeSH Terms]) OR
("phase behav*"[Title/Abstract] OR "phase behav*"[MeSH Terms]) OR
("behav* of chem*"[Title/Abstract] OR "behav* of chem*"[MeSH Terms]) OR
("behav* of contamin*"[Title/Abstract] OR "behav* of contamin*"[MeSH
Terms]) OR ("behav* of comp*"[Title/Abstract] OR "behav* of comp*"[MeSH

```
Terms]) OR ("behav* of pollut*"[Title/Abstract] OR "behav* of
pollut*"[MeSH Terms]) OR ("drug discovery"[Title/Abstract] OR "drug
discovery"[MeSH Terms]) OR ("drug development"[Title/Abstract] OR "drug
development"[MeSH Terms]) OR ("marine corps"[Title/Abstract] OR "marine
corps"[MeSH Terms]) OR ("drug design"[Title/Abstract] OR "drug
design"[MeSH Terms]) OR ("essential oil"[Title/Abstract] OR "essential
oil"[MeSH Terms])) AND Journal Article[Publication Type]
```

### 2. Search string — VTAs in biomedical science (PMC)

```
((("behav*"[tiab] OR "behav*"[Body]) OR ("locomot*"[tiab] OR
"locomot*"[Body])) AND ((("rodent*"[tiab] OR "rodent*"[Body]) OR
("zebrafish"[tiab] OR "zebrafish"[Body]) OR ("mouse"[tiab] OR
"mouse"[Body]) OR ("rat"[tiab] OR "rat"[Body]))) AND ((("behavior"[All
Fields]))) AND ((("EthoVision"[tiab] OR "EthoVision"[Body]) OR
("DeepLabCut"[tiab] OR "DeepLabCut"[Body]) OR ("DLC"[tiab] OR
"DLC"[Body]) OR ("SLEAP"[tiab] OR "SLEAP"[Body]) OR ("idTracker"[tiab] OR
"idTracker"[Body]) OR ("ToxTrac"[tiab] OR "ToxTrac"[Body]) OR
("ToxMate"[tiab] OR "ToxMate"[Body]) OR ("Tracktor"[tiab] OR
"Tracktor"[Body]) OR ("TrackMate"[tiab] OR "TrackMate"[Body]) OR
("ZebraBox"[tiab] OR "ZebraBox"[Body]) OR ("ZebraLab"[tiab] OR
"ZebraLab"[Body]))))
```
